# Reference genome based benchmark of functional annotation tools for prokaryotes and eukaryotes

**DOI:** 10.64898/2026.12.11.772635

**Authors:** Bruno Henrique Dias de Oliva, Marylu Mardegan de Lima, Pedro Rodrigues Rocha, João Vitor Uliana, Guilherme Magre Fernandes, Isabela Victorino da Silva Amatto, Tiago Cabral Borelli, Nadia Monesi, Ricardo Roberto da Silva

**Author notes:** Contributed equally (Bruno Henrique Dias de Oliva, Marylu Mardegan de Lima, Pedro Rodrigues Rocha).

## Abstract

**Background:** Functional annotation is the cornerstone of bioinformatics, and several pipelines are available to annotate prokaryotic and eukaryotic genomes. Nevertheless, no benchmarking effort has specifically addressed the performance of annotation tools by comparing their output against manually curated genomes.

**Results:** Here, we benchmarked four annotation pipelines for prokaryotes (Prokka, Bakta, EggNOG-mapper, PGAP) and four for eukaryotes (KofamScan, EggNOG-mapper, InterProScan, and Pannzer2) against curated RefSeq annotations. For prokaryotes, we used *Escherichia coli* K-12 and *Bacillus subtilis* 168, and for eukaryotes, *Saccharomyces cerevisiae* S288C and *Drosophila melanogaster*. We compared the informativeness *of ab initio* annotation and product description by assessing whether the tool over- or under-annotated a reference protein. In prokaryotes, PGAP presented the highest structural agreement (F1 = 0.97 for *B. subtilis* and 0.93 for *E. coli*), whereas the Prodigal-based tools scored 0.88–0.90. Tools with the highest agreement on informative descriptions over-annotated. Identifier concordance depended on each tool’s database, and Prokka showed the lowest match rate (44.7% in *B. subtilis*), given its discontinuation. Eukaryotic outputs required tool-specific normalization, and InterProScan showed the highest under-annotation. Some apparent tool errors are actually more accurate than outdated or conservative reference entries, including genes with experimentally validated functions that RefSeq still labels as uncharacterized and true errors, such as annotations driven by shared domain signatures rather than specific functions.

**Conclusions:** Our analysis shows that no tool was superior across all criteria. Performance depended on the goal, the organism, and the design of each tool’s database. We provide practical recommendations for pipeline selection and an automated, reproducible workflow to run and summarize open-source annotators.

## 1. Background

Genome annotation is the backbone of translating raw biological sequences into human-readable information. With the fall in sequencing costs and the rise in computational power and methods, this process has played a central role in bioinformatics for more than 40 years [1, 2]. This workflow is further divided into structural annotation, also called gene prediction, and functional annotation. Although the challenges and underlying methods differ, prokaryotes and eukaryotes undergo the same two phases [3].

Despite being used as the first step in many applied research workflows, functional annotation remains an open problem. The unknown genes and proteins of a given organism, termed the *y-ome* [4], constitute a significant portion of the genome, even in extensively studied model organisms. For example, estimates for *Escherichia coli* K-12 MG1655 indicate that 15.5% of its genes are completely uncharacterized, with an additional 26.3% being only partially characterized [5].

This distinction regarding partial characterization is important, as there are multiple ways to functionally annotate a gene product, such as a specific functional description, a Gene Ontology (GO) term, an Enzyme Commission (EC) number, a protein family, or a structural domain, among others. Moreover, each of these assignments can be supported by varying degrees of evidence, including experimental validation, inference from sequence similarity, orthology, predictive models, and other computational evidence.

To encompass these different levels of information, several software and pipelines have been developed for both structural and functional annotation. Most of them rely, at least in part, on sequence similarity to apply algorithms to define a function [6]. Depending on the goals, the software might be specialized in a particular domain, such as detecting ncRNAs or antimicrobial resistance proteins, or be a general annotator, which is widely adopted due to its practical advantage: aggregating several tools, databases, and decision rules to assign both structural and functional annotations [7–12]. Given the variability in methods, tools, and results, several attempts have been made to benchmark tools and approaches for protein annotation. One major example is the Critical Assessment of Functional Annotation challenge, which is a major step in evaluating prediction methods by using proteins that were experimentally validated only after the submission deadlines and by using very strict, clear GO term annotations [13]. Earlier, Liu and collaborators combined text analysis and manual curation to compare several annotation tools, but this study is now more than a decade old and does not reflect current software and databases [14]. More recently, Jundzill and colleagues benchmarked four prokaryotic annotation tools across a large set of genomes by introducing artificial errors to assess robustness; however, their work did not evaluate the results against literature-curated functional annotations [15].

To our knowledge, no work has benchmarked both prokaryotic and eukaryotic tools against manually curated model organisms to assess tools’ accuracy relative to what is known about each genome in the literature. To address these gaps, we benchmarked eight annotation pipelines, four prokaryotic and four eukaryotic, against four curated RefSeq annotations for extensively characterized model organisms: *Escherichia coli* K-12, *Bacillus subtilis* 168, *Saccharomyces cerevisiae* S288C, and *Drosophila melanogaster.* We evaluated performance using structural annotation concordance, functional descriptions, database identifiers, and manually selected proteins. Our results highlight inconsistencies and the difficulties of directly comparing tools. We also show that the reference genome annotations of some of the most studied model organisms contain inconsistencies, which can be verified upon reannotation. Finally, we describe an automated workflow that compiles and concatenates results from several widely used open-source annotation tools, enabling users to perform annotation and summarization.

## 2. Results

To assess how well functional annotation tools perform across biological domains, we analyzed four prokaryotic and four eukaryotic annotation pipelines using two well-studied model organisms from each domain. Even though the evaluation approaches varied with the tools’ input requirements and output types, both benchmarks emphasized gene prediction and the content of functional descriptions. In the prokaryote benchmark, we also evaluated the agreement of structural annotations and protein identifications via database identifiers.

### 2.1. Prokaryotic benchmark

#### 2.1.1. Structural Annotation Performance

Overall, gene prediction results were consistent across the evaluated genomes, though predictive performance varied depending on the underlying *ab initio* gene identification algorithms used by the pipelines. Using strict coordinate matching (exact start, stop, and strand orientation) against the curated reference genomes, PGAP achieved the highest structural precision and recall, with F1-scores of 0.97 for *B. subtilis* and 0.93 for *E. coli*. In contrast, Prokka, Bakta, and EggNOG-mapper exhibited slightly lower metrics, with F1-scores ranging from 0.88 to 0.90 across both organisms (Table 1).

**Table 1.** Performance metrics of gene prediction compared to the ground truth.

| Organism | Annotation Tool | Precision | Recall | F1-score |
|---|---|---|---|---|
| *B. subtilis* | PGAP | **0.96** | **0.98** | **0.97** |
|  | Bakta | 0.88 | 0.88 | 0.88 |
|  | Prokka | 0.88 | 0.88 | 0.88 |
|  | EggNOG | 0.88 | 0.88 | 0.88 |
| *E. coli* | PGAP | **0.92** | **0.94** | **0.93** |
|  | Bakta | 0.90 | 0.91 | 0.90 |
|  | Prokka | 0.90 | 0.89 | 0.89 |
|  | EggNOG | 0.90 | 0.89 | 0.89 |

Figure 1 shows that most predicted CDSs (87.7% for *B. subtilis* and 87.4% for *E. coli*) were correctly identified by all tools, with sub-clusters of varying sizes; the most relevant distinction lies in the separation between gene prediction strategies, as considered in the discussion section. Because of the strict rule used to define concordance among CDSs, based on exact genomic coordinates, some genes might have nearly identical sequences but different start sites. For example, the *gyrB* gene from *B. subtilis*, as predicted by Prodigal, starts at site 4,861 (start codon GTG), and by GeneMarkS at 4,867 (start codon ATG), but it is essentially the same gene. This explains why some sequences are exclusive to some tools. The genomic locations of all CDSs, along with their product descriptions for each tool, are provided in Supplementary Tables 1 and 2 for *B. subtilis* and *E. coli*, respectively.

**Figure 1.**
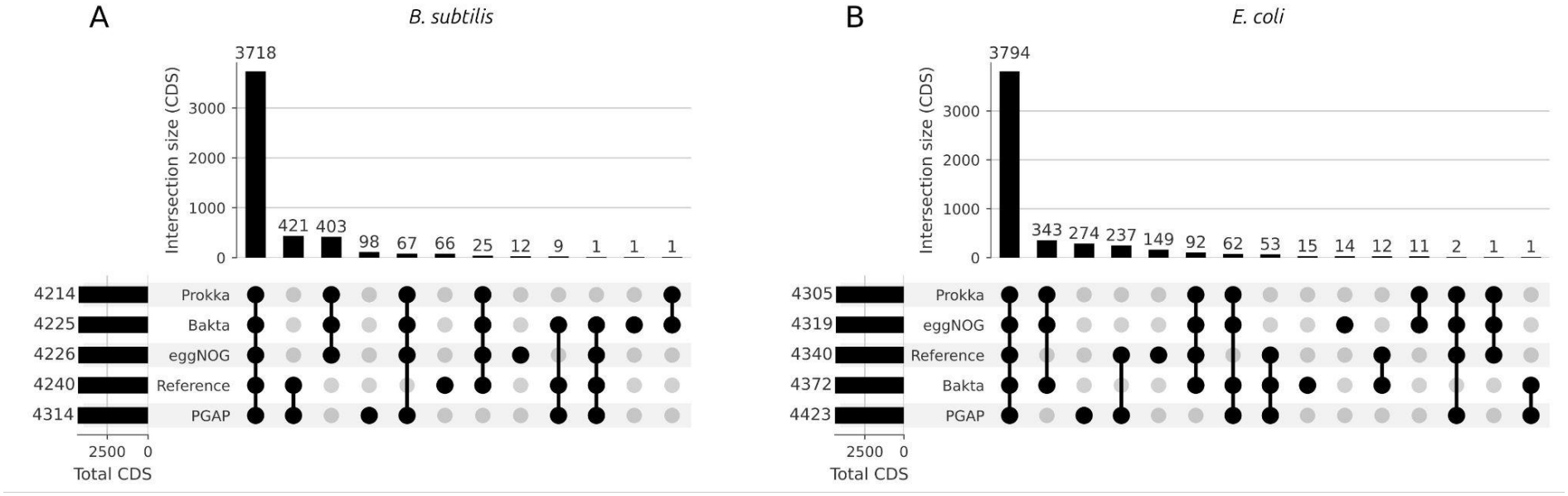
Upset plots showing the intersection of predicted coding sequences (CDS) among annotation tools and the reference for (A) *B. subtilis* and (B) *E. coli*. Vertical bars indicate intersection sizes, and the dot matrix shows which tools contribute to each intersection. PGAP and BAKTA can predict more CDSs than the references because the tools tag some pseudogene regions as CDSs, whereas other tools exclude them from the CDS category.

#### 2.1.2. Product Description Analysis

All concordant CDSs (n = 3,718 for *B. subtilis* and n = 3,794 for *E. coli*) were evaluated based on their product descriptions. These definitions were classified as either informative or non-informative, enabling comparison between each annotation tool and the reference (ground truth) annotation. This classification distinguished four scenarios: (i) informative agreement, where both the tool and the ground truth provide informative descriptions; (ii) non-informative agreement, where both assign vague or hypothetical descriptions; (iii) under-annotation, where the tool provides a vague or hypothetical description but the ground truth is informative; and (iv) over-annotation, where the ground truth description is vague or hypothetical but the tool provides a more specific annotation. Figure 2 displays the distribution of these scenarios across tools and organisms.

**Figure 2.**
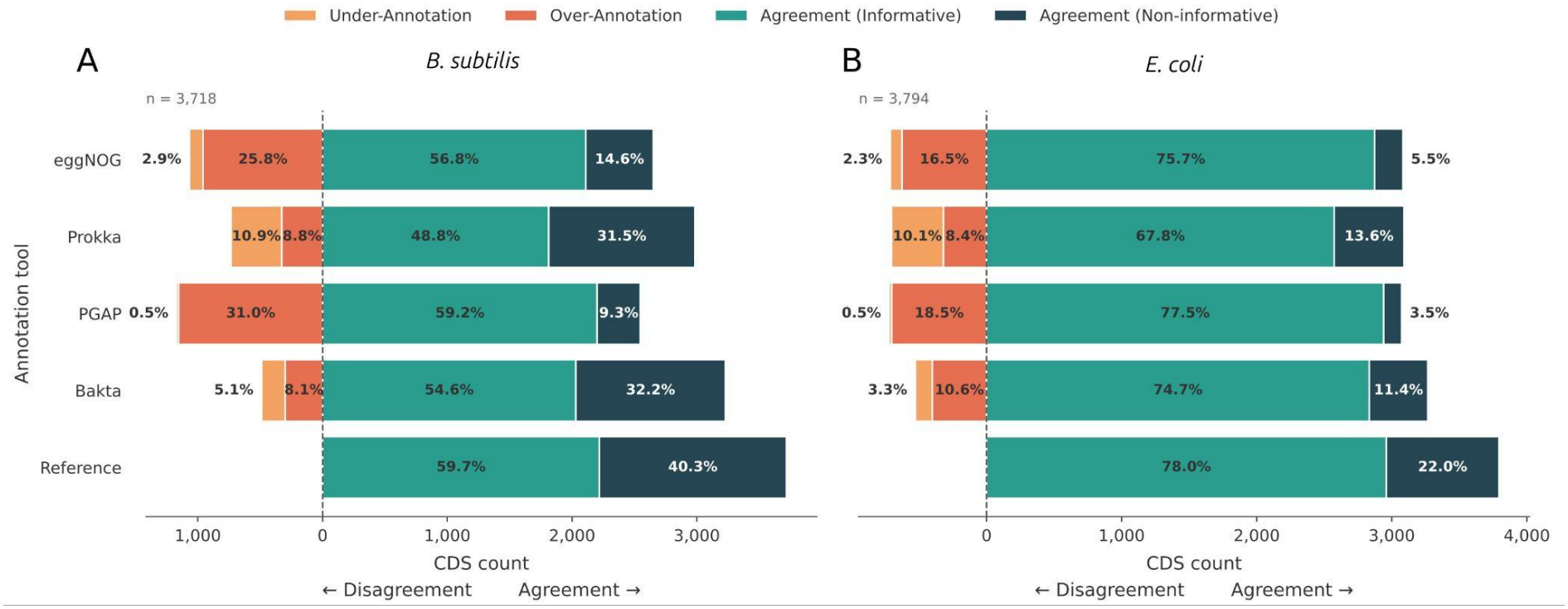
Product descriptions relative to the NCBI RefSeq ground truth for (A) *B. subtilis* and (B) *E. coli*. Stacked bars summarize, for each tool, how protein descriptions compare to the reference after classifying annotations as *informative* or *uninformative* (generic terms such as “hypothetical”, “unknown”, or “uncharacterized”). Categories are: Informative Agreement (tool and reference informative), Non-informative Agreement (tool and reference uninformative), Over-Annotation (tool informative while reference uninformative), and Under-Annotation (tool uninformative while reference informative). Bar lengths represent the number of proteins (matched by CDS coordinates), and percentages indicate the fraction within each tool.

The two bacteria exhibited different rates of product description. For *B. subtilis*, the ground truth contained 59.7% informative descriptions and 40.3% non-informative ones. In contrast, *E. coli* had 78.0% informative descriptions and only 22.0% non-informative descriptions. For both organisms, PGAP achieved the highest overall agreement with the ground truth and almost no under-annotation cases. Consequently, it also presented the highest rate of over-annotation. Bakta and EggNOG performed similarly, though the latter was more prone to over-annotation. Prokka presented the fewest informative agreement cases. Furthermore, in *E. coli*, Prokka accounted for the largest share of uninformative agreement (13.6 of 22%). Table 2 highlights a varied set of examples of under- and over-annotation and demonstrates that issues may arise from different sources, such as divergent names, inconsistencies in the RefSeq genomes (ground truth), and other cases detailed in the discussion.

**Table 2.** Manually selected examples of prokaryotic annotation issues by four tools and the reference ground truth, divided by organism. The referenced studies are evidence of the protein’s characterized activity or the likely source of the annotation, when available.

| ***B. subtilis*** |  |  |  |  |  |  |  |
| **Gene / CDS** | **RefSeq** | **PGAP** | **EggNOG** | **Bakta** | **Prokka** | **Annotation Issue** | **Ref.** |
|---|---|---|---|---|---|---|---|
| **yyaL / 4191198_4193267_+** | hypothetical protein | thioredoxin domain-containing protein | COG1331 Highly conserved protein containing a thioredoxin domain | putative protein YyaL | Cellobiose 2-epimerase | Over-annotation in PGAP, EggNOG, and Prokka | - |
| **yaaI / vibB / 25221_25766_-** | putative amidase (isochorismatase family) | isochorismatase family cysteine hydrolase | COG1335 Amidases related to nicotinamidase | putative isochorismatase family protein YaaI | Vibriobactin-specific isochorismatase | Over-annotation in PGAP, EggNOG, and Prokka | - |
| **ykyB / kre / 1474560_1475024_-** | regulator of transcription factor ComK function via modulation of mRNA stability | YkyB family protein | YkyB-like protein | putative protein YkyB | hypothetical protein | Under-annotation in Bakta and Prokka | [16] |
| **yjcA / 1252177_1252533_+** | sporulation-specific protein | sporulation protein YjcA | Protein of unknown function (DUF1360) | sporulation protein YjcA | Sporulation protein YjcA | Under-annotation in EggNOG | [17] |
| **ymaG / 1865512_1865787_-** | inner spore coat protein - 3B cell wall associated protein | hypothetical protein | - | putative protein YmaG | hypothetical protein | Under-annotation in PGAP, Bakta, Prokka and EggNOG | [18] |
| ***E. coli*** |  |  |  |  |  |  |  |
| **ygjP / 3235960_3236463_+** | putative metal-dependent hydrolase | M48 family metallopeptidase | Specifically catalyzes the hydrolysis of UTP to UMP and diphosphate in vitro, albeit at apparently slow rate. | UTP pyrophosphatase | UTP pyrophosphatase | Over-annotation in PGAP, Bakta, EggNOG and Prokka | [19] |
| **yhhY / aaaT 3581138_3581626_+** | N-acetyltransferase YhhY | N-acetyltransferase | Catalyzes the N-acetylation of L-phenylalanine and L- methionine using acetyl-CoA as acetyl donor in vitro. | N-acetyltransferase | L-amino acid N-acetyltransferase AaaT | Divergent gene name | [19] |
| **yciO / 1324098_1324718_+** | putative RNA-binding protein YciO | L-threonylcarbamoyladenylate synthase | Belongs to the SUA5 family | L-threonylcarbamoyladenylate synthase | putative protein YciO | Over-annotation in PGAP, EggNOG, and Prokka | [20] |
| **fetA / 515919_516596_+** | putative iron ABC exporter ATP-binding subunit FetA | iron efflux ABC transporter ATP-binding subunit FetA | Part of the ABC transporter complex FetAB, which is probably involved in iron export. | iron efflux ABC transporter ATP-binding subunit FetA | putative iron export ATP-binding protein FetA | Over-annotation in PGAP, EggNOG, and Bakta | [21] |
| **ycbK / mepK 983075_983623_+** | peptidoglycan LD-endopeptidase | DUF882 domain-containing protein | protein conserved in bacteria | putative protein YcbK | hypothetical protein | Under-annotation in PGAP, Bakta, and Prokka | [22] |
| **ytfK / 4439587_4439793_+** | stringent response modulator YtfK | DUF1107 domain-containing protein | Protein of unknown function (DUF1107) | putative protein YtfK | hypothetical protein | Under-annotation in PGAP, EggNOG, Bakta, and Prokka | [23] |

#### 2.1.3. Database ID matching

By reviewing the product descriptions, we could get a sense of which proteins each tool covered and whether an explanation also appeared in the reference. However, to determine whether the tool correctly identified the same protein as the reference, we checked exact matching of primary UniProtKB identifiers (Figure 3). For *B. subtilis*, Bakta, EggNOG-mapper, and PGAP achieved high exact UniProtKB rates (99.4%, 97.3%, and 88.1%, respectively). In contrast, Prokka achieved an ID match rate of 44.7%, well below that of other tools. There was little to no variation in the exact ID match rate and the UniRef100 match rate. In contrast, for *E. coli*, EggNOG-mapper had the lowest percentage of matching IDs, likely because it uses unique identifiers and lacks standardization. Unlike *B. subtilis*, it assigns its own codes to various taxIDs, making it difficult to map UniProt IDs, even though they might be correct after a thorough manual inspection. Additionally, PGAP performed better with UniRef100 than with exact matches because primary identifiers can differ due to strain-specific naming conventions and taxonomic fragmentation.

**Figure 3.**
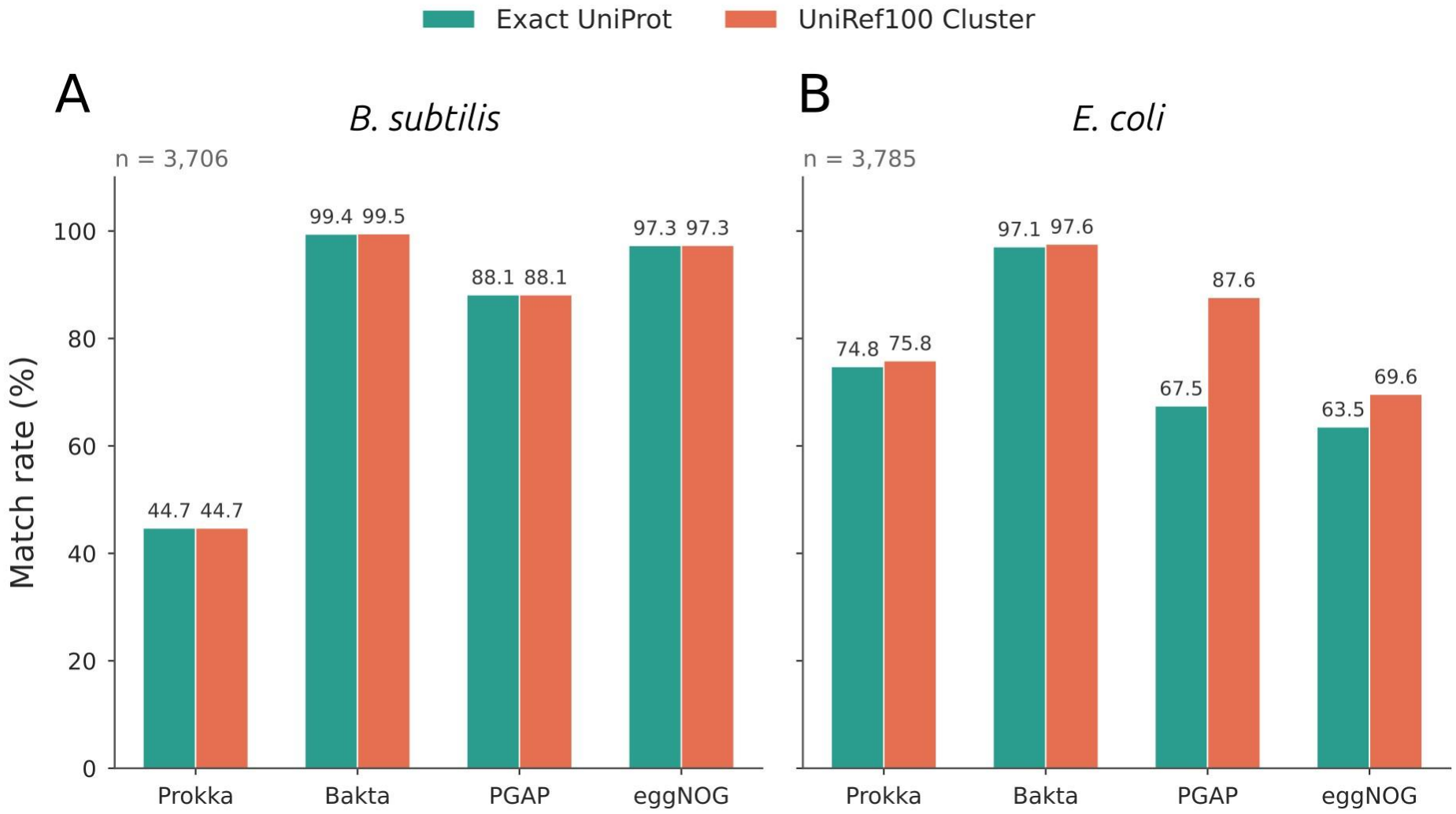
Database ID matching for a) *B. subtilis* and b) *E. coli*. Percentages are the number of proteins (out of the total concordant CDSs) that had the exact UniProt identifier (green) or the same UniRef100 identifier (orange).

### 2.2. Eukaryotic Benchmark

#### 2.2.1. Tool-specific RNA_ID processing summary

For the eukaryotic benchmark, we used the *D. melanogaster* (GCF_000001215.4) and *S. cerevisiae* genomes (GCF_000146045.2). Unlike prokaryotic tools, which use genomic sequences for functional annotation, eukaryotic tools require protein sequences as input. Building on the approach used in the prokaryotic benchmark workflow and the need to standardize protein sequences for both species and all tools, we retrieved all protein sequences encoded by both genomes from their genomic FASTA files using the GffRead tool. These protein sequences were then provided as input to KofamScan, Pannzer2, EggNog, and InterProScan. To standardize protein sequence identifiers, we adopted the term “RNA_ID” to denote the individual identifier of the transcript from which each protein sequence was derived. To allow an unbiased comparison across all tools, we first standardized the tools’ outputs. During this process, we observed specificities unique to each tool. For instance, KofamScan identified potential functional annotations for 87.92% of proteins in *S. cerevisiae* and 91,66% in *D. melanogaster*. However, this number dropped to 61.60% and 55.69%, respectively, when the tool’s specific hit criteria were applied (see the Methods section), retaining only hits whose scores exceeded the adaptive threshold precomputed for the corresponding HMM profile in the KOfam database.

Regarding the web-based tool Pannzer2, the output included all RNA_IDs submitted as input, even those without a functional annotation. To continue our analysis, we excluded entries without functional annotation to determine how many RNA_IDs were accurately identified, which corresponds to 89,27% for *S. cerevisiae* and 87,73% for *D. melanogaster*. EggNOG identified 91.55% of RNA_IDs for *S. cerevisiae* and 94.56% for *D. melanogaster*, requiring no further processing beyond the initial RNA_ID selection. Finally, because InterProScan generates multiple entries for the same RNA_ID, filtering was applied based on functional annotation databases and the lowest e-value, resulting in the retention of 79.82% of RNA_IDs for *S. cerevisiae* and 83.62% for *D. melanogaster*.

Since the *D. melanogaster* RefSeq includes alternative transcript isoforms, a second filtering step was performed. The *locus_tag*, which identifies the gene locus, was retrieved to associate different transcript isoforms from the same gene with a single identifier. Then, we selected the first isoform listed (first RNA_ID) on all annotation outputs and on the ground-truth reference (see Methods section). After these processing steps, only one protein isoform for each *locus_tag* was retained for *D. melanogaster* (Figure 4). All RNA_IDs selected for further analysis, along with their locus tags and descriptions from each tool, are listed in Supplementary Tables 3 (*S. cerevisiae*) and 4 (*D. melanogaster*). The complete set of *D. melanogaster* isoforms can be found in Supplementary Table 5.

**Figure 4.**
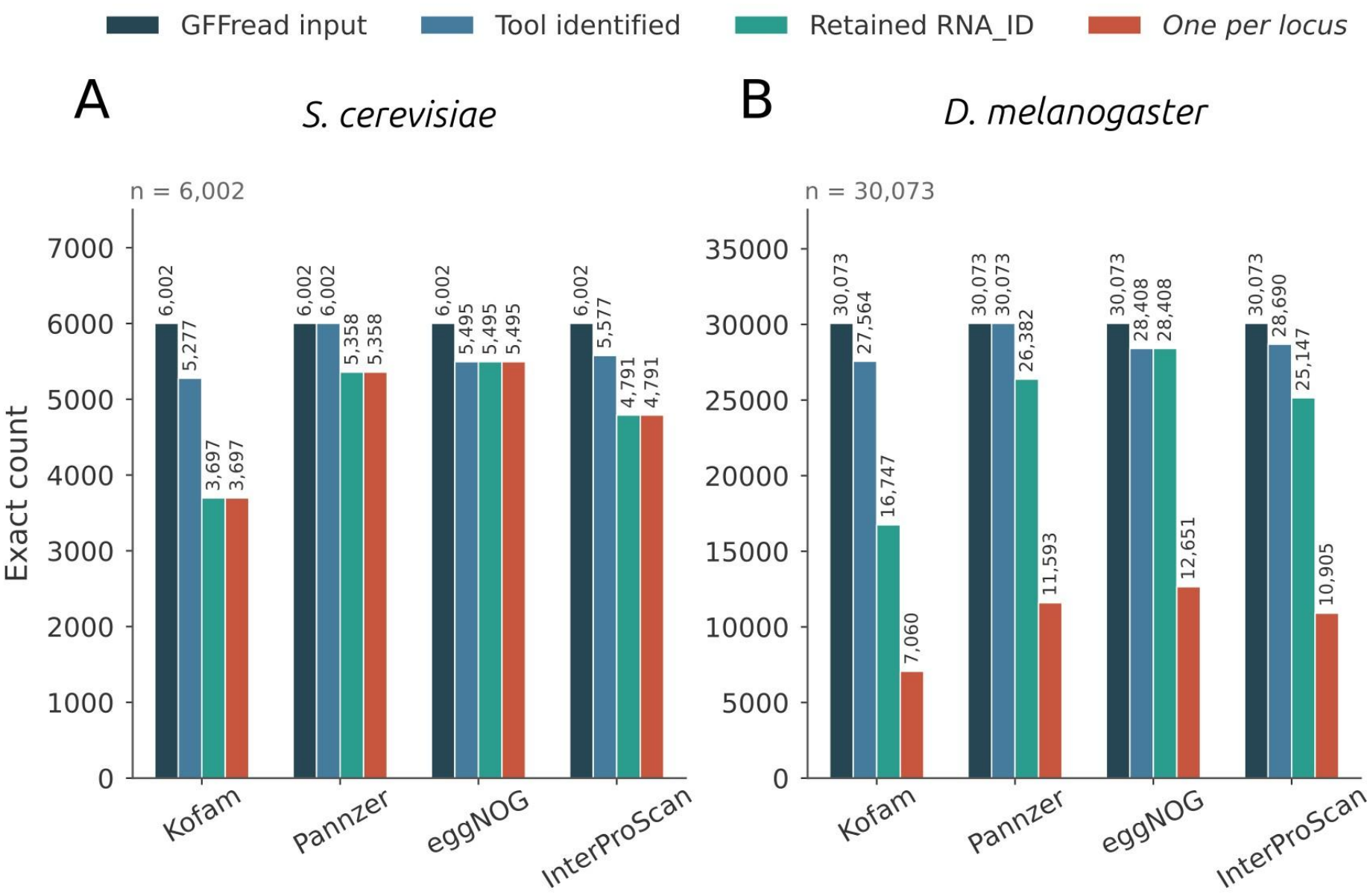
RNA_ID identification, filtering, and retention across functional annotation for *S. cerevisiae* and *D. melanogaster*. The bars represent the number of RNA_IDs provided as input from GFFread, identified in the tool’s output, retained after tool-specific filtering, and the number of representative RNA_IDs. Values above the bars indicate the exact number of RNA_IDs at each processing step.

#### 2.2.2. Annotated (hit) vs Non-Annotated (no-hit) Proteins

Regarding the eukaryotic benchmark, our first question was how well each tool identifies protein functions across species. For *S. cerevisiae*, 3408 RNA_IDs are shared amongst all tools and the NCBI RefSeq reference (56.8%) (Figure 5). In terms of set sizes, the reference dataset contained 6,002 RNA_IDs, whereas the tool outputs ranged from 3,697 (Kofam) to 5,495 (EggNOG), and Pannzer2 and InterProScan identified 5,358 and 4,791 RNA_IDs, respectively (Supplementary Table 3). A large subset of RNA_IDs was not retained in the KofamScan output due to filtering criteria applied during normalization. In addition, 375 RNA_IDs were found exclusively in the reference dataset (Supplementary Table 6).

**Figure 5.**
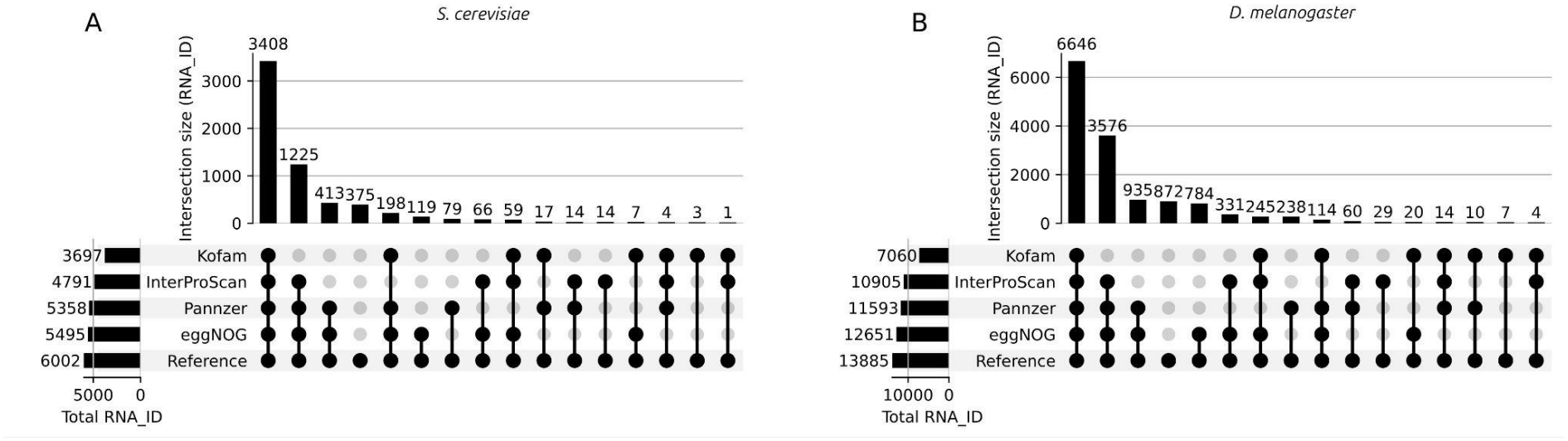
Upset plots showing the intersection of RNA_IDs among annotation tools for (A) *S. cerevisiae* and (B) *D. melanogaster*. Vertical bars indicate intersection sizes, and the dot matrix shows which tools contribute to each intersection.

For *D. melanogaster*, the shared core comprised 6,646 RNA_IDs present across all tools and the reference (47.9%) (Figure 5). The total reference dataset contained 13,885 IDs (after the isoform removal described above) (Supplementary Table 4), and tool outputs ranged from 7,060 (Kofam) to 12,651 (EggNOG), while InterProScan and Pannzer2 reported 10,905 and 11,593 IDs, respectively. As in *S. cerevisiae*, a substantial overlap was observed among the annotation outputs, although the intersection with Kofam was considerably smaller, comprising only 3,648 *RNA_IDs*. In addition, 872 *RNA_IDs* were found exclusively in the *D. melanogaster* reference dataset (Supplementary Table 7).

#### 2.2.3. Product Description Analysis

In the second step, we performed an annotation quality assessment. We used the same product description analysis as the one previously detailed for the prokaryotic annotation benchmark. For *S. cerevisiae*, Pannzer2, Kofam, and EggNOG showed patterns similar to the ground truth, with high rates of informative agreement 94.2%, 94.8%, and 95.2%, respectively, and a few cases of over- or under-annotation (Figure 6). InterProScan had higher rates of under-annotation (17.1%), resulting in substantially lower rates of informative agreement. Regarding non-informative agreement, most tools performed similarly, with EggNOG last (0.0%) and InterProScan first (1.5%), out of a maximum of 4.8% on reference. In contrast, for *D. melanogaster,* the reference contained a higher percentage (25.3%) of non-informative annotations, something no tool came close to, with the closest being InterProScan (5.7%). This tool also had a higher percentage of under-annotated annotations (14.9%). As a consequence of few non-informative annotations, over-annotations were more common for *D. melanogaster.* As in the prokaryotic benchmark, tools with the highest rates of informative agreement were also the highest over-annotators (Pannzer2, Kofam, and EggNOG).

**Figure 6.**
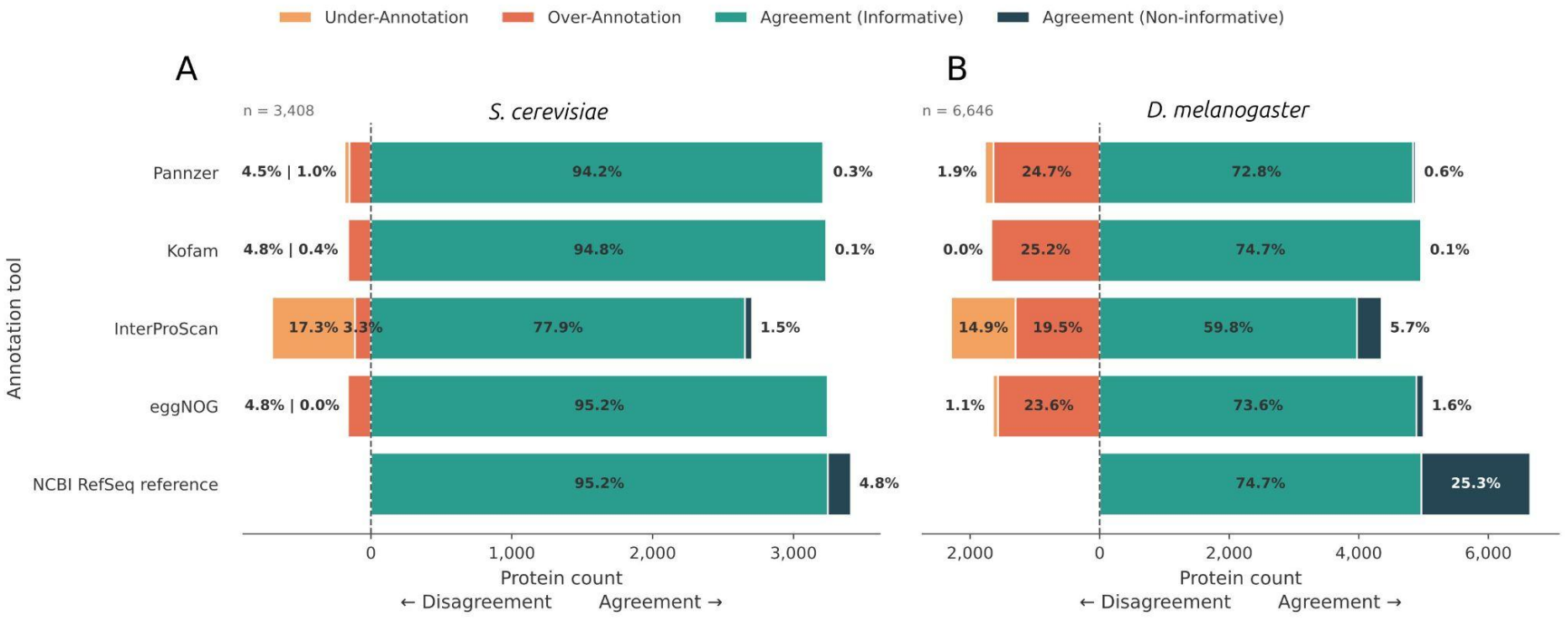
Comparison of product descriptions for concordant proteins relative to the NCBI RefSeq ground truth for (A) *S. cerevisiae* and (B) *D. melanogaster*. Stacked bars summarize, for each tool, how protein descriptions compare to the reference after classifying annotations as *informative* or *uninformative* (generic terms such as “hypothetical”, “unknown”, or “uncharacterized”). Categories are: Informative Agreement (tool and reference informative), Uninformative Agreement (tool and reference uninformative), Over-Annotation (tool informative while reference uninformative), and Under-Annotation (tool uninformative while reference informative). Bar lengths represent the number of proteins (matched by RNA_ID), and percentages indicate the fraction within each tool.

Although both species show over 50% agreement in informative content, we manually analyzed a few specific cases where annotations differed, and present them in Table 3.

**Table 3.** Manually selected examples of eukaryotic annotation issues by four tools and the reference ground truth, presented by organism. Studies referenced are evidence of the protein’s activity characterization or the likely source of the annotation, when available.

| ***S. cerevisiae*** |  |  |  |  |  |  |  |
| **Locus Tag / RNA_ID** | **RefSeq** | **KOfam** | **EggNOG** | **PANNZER2** | **InterProScan** | **Annotation Issue** | **Ref.** |
|---|---|---|---|---|---|---|---|
| **YFR018C / rna-NM_001179983.1** | uncharacterized protein YFR018C | glutaminyl-peptide cyclotransferase [EC:2.3.2.5] | Belongs to the peptidase M28 family | Peptide hydrolase | Glutaminyl-peptide cyclotransferase-like | Over-annotation in KOfam, EggNOG, PANNZER2 and InterProScan | [24] |
| **YDL144C / rna-NM_001180204.1** | uncharacterized protein YDL144C | 2-dehydropantoate 2-reductase [EC:1.1.1.169] | Saccharomyces cerevisiae YDL144c | Ketopantoate reductase | Ketopantoate Reductase-Related | Over-annotation in KOfam, PANNZER2 and InterProScan | [25] |
| **YKL046C / rna-NM_001179612.1** | putative mannan endo-1,6-alpha-mannosidase | mannan endo-1,6-alpha-mannosidase [EC:3.2.1.101] | Mannan endo-1,6-alpha-mannosidase | Mannan endo-1,6-alpha-mannosidase | Mannan endo-1,6-alpha-mannosidase | Over-annotation in KOfam, EggNOG, PANNZER2 and InterProScan | [26] |
| **YJR133W / rna-NM_001181791.1** | xanthine phosphoribosyltransferase | uncharacterized protein | to uniprot P47165 Saccharomyces cerevisiae YJR133w XPT1 xanthine phosphoribosyl transferase | Similar to Saccharomyces cerevisiae YJR133W XPT1 Xanthine-guanine phosphoribosyl transferase, required for xanthine utilization and for optimal utilization of guanine | — | Under-annotation in KOfam and InterProScan | [27] |
| **YPR170W-B / rna-NM_001184525.1** | uncharacterized protein YPR170W-B | ribonuclease kappa [EC:3.1.-.-] | Saccharomyces cerevisiae YPR170W-B | V-type proton ATPase subunit f | Ribonuclease kappa | Over-annotation in KOfam, PANNZER2 and InterProScan | [28] |
| ***D. melanogaster*** |  |  |  |  |  |  |  |
| **Dmel_CG17683 / rna-NM_001042963.2** | uncharacterized protein Dmel_CG17683 | cytosolic iron-sulfur assembly component 3 | Component of the cytosolic iron-sulfur (Fe S) protein assembly machinery. Required for maturation of extramitochondrial Fe S proteins (By similarity) | Nuclear prelamin A recognition factor-like protein (Fragment) | Cytosolic Fe-S Cluster Assembly Factor | Over-annotation in all tools | [29] |
| **Dmel_CG3558 / rna-NM-001144305.2** | uncharacterized protein Dmel_CG3558 | FHF complex subunit HOOK interacting protein 1 | Retinoic acid induced 16-like protein | FHF complex subunit HOOK-interacting protein C-terminal domain-containing protein | FHF complex subunit HOOK interacting protein | Over-annotation in all tools. | [30] |
| **Dmel_CG9904 / rna-NM_130656.4** | seipin | seipin | Putative adipose-regulatory protein (Seipin) | Seipin | Seipin family | Under-annotation of EggNOG | [31] |
| **Dmel_CG3234 / rna-NM_001014463.4** | timeless | timeless | Required for the production of circadian rhythms. The biological cycle depends on the rhythmic formation and nuclear localization of the TIM-PER complex. Light induces the degradation of TIM, which promotes elimination of PER. Nuclear activity of the heterodimer coordinatively regulates PER and TIM transcription through a negative feedback loop. Behaves as a negative element in circadian transcriptional loop. Does not appear to bind DNA, suggesting indirect transcriptional inhibition | Putative dna topoisomerase i-interacting protein | Timeless | Under-annotation of PANNZER2 | [32] |
| **Dmel_CG1239 / rna-NM_001300256.1** | uncharacterized protein Dmel_CG1239 | 7SK snRNA methylphosphate capping enzyme [EC:2.1.1.-] | Protein methyltransferase activity. It is involved in the biological process described with protein methylation | RNA methyltransferase | RNA methyltransferase Bin3-like | Over-annotation in all tools | [33] |

## 3. Discussion

Differences in annotation results for prokaryotes across tools are directly related to the underlying gene prediction methodologies. The similar results achieved by Prokka, Bakta, and EggNOG can be attributed to their shared reliance on Prodigal. Prodigal employs a self-training algorithm that statistically determines start and stop codons from the input genome. Variability among Prodigal-based tools is largely introduced post-prediction, and Bakta, for example, uses methods such as AntiFam [34] to remove potentially spurious CDSs, resulting in marginal performance improvements. In contrast, PGAP employs a fundamentally different approach, utilizing ORFfinder alongside GeneMarkS+ and aligning sequences with curated Hidden Markov Model (HMM) libraries to ensure CDSs have supporting evidence.

Given that the *B. subtilis* curated ground truth annotations were processed through the PGAP pipeline before manual curation, its superior F1-score is methodologically expected. In *E. coli*, where annotation is performed entirely by EcoCyc [35], the gap between PGAP’s performance and that of other tools is smaller. A recent prokaryotic gene prediction benchmark ranked both Prodigal and GeneMarkS2 as top-tier predictors, although their performance was highly dependent on the target organism [36]. Given that the majority of CDSs were present across all tools and the start-stop differences were minimal, we can assume that downstream functional annotation performance was not significantly affected by these missing proteins. Therefore, the observed differences are most likely due to divergence in the actual annotations rather than to errors in structural gene prediction.

Functional annotation includes the protein function description provided by each tool. These descriptions may originate from different databases and undergo various parsing and pre-processing methods. For example, EggNOG-mapper retrieves its descriptions from the STRING database [37], whereas Bakta and Prokka primarily rely on UniProt as their main source of descriptions. EggNOG-mapper often generates longer protein descriptions, which complicates straightforward cross-tool comparisons. In other cases, descriptions may undergo minor changes, such as in Bakta, where terms like “uncharacterized” are replaced with “putative,” or alternative names may be proposed for a protein. This aspect of annotation is important because product descriptions serve as a primary source of information and, sometimes, as the sole identifier, especially for non-computational biologists, since a human-readable definition is easier to work with than IDs or sequences [38].

Regardless of the inconsistent ways of describing a protein and beyond the tools assessed in this work, one common pitfall among benchmarking efforts and new annotation software is the over-focus on beating metrics such as “hypothetical proteins” rates or outputting the maximum amount of information, rather than actually aiming to provide the closest results to the ground truth as possible [39–43]. This is further reinforced in computational biology, since most novel methods are evaluated by their developers, a pattern described as the self-assessment trap [44]. In this particular case, an unknown description such as “putative” or “hypothetical” is a core result, and adding information not confirmed by manually curated references may not provide additional value.

Continuous literature-based curation efforts on model organisms, such as EcoCyc [35], *B. subtilis* [45], *Saccharomyces* Genome Database [46], and FlyBase [47], although time- and resource-intensive, are important to set a standard, for which novel methods not only can compare themselves on how well they perform, but also on how well they should be able to perform. Of course, this is not foolproof, but it can mitigate the drawbacks of relying on arbitrary target metrics that are easily influenced by propagated errors, which are common in protein databases [48]. While nomenclature guidelines exist to standardize how protein names and descriptions should be formatted [49], they are not always followed by databases and automatic annotators, which aggregate information from various sources and are not always clear about the source of the description. This is a known limitation of our description comparison, for which the categorization into “informative” and “not-informative” is not always smooth. Vague definitions that do not contain conventional terms, such as “membrane protein”, “transporter”, or even “protein conserved in bacteria”, are considered informative and are not necessarily correct annotations. Regardless, for the ground truth of *B. subtilis,* evidence is presented at multiple levels in the existing literature, making it easier to identify proteins such as ymaG (Table 2), which is experimentally validated as a spore protein [18] and classified as either hypothetical or putative by all other tools.

However, there are also instances where the under- or over-annotation cases align more closely with the tools’ results than the reference we used as the ground truth, although it’s difficult to determine the reasons for this disagreement. For example, the *E. coli* protein yciO (Table 2) had its function experimentally validated by Kim *et al.* (2023) as an L-threonylcarbamoyladenylate synthase. This has not been updated in Prokka and EggNOG, nor in the reference, while it has been in Bakta and PGAP. A similar issue can be found when investigating 12 *E. coli* proteins discovered and characterized by Sévin et al. (2017), which, despite being described in the same study, are not universally updated across tools: EggNOG updated the product descriptions for all 12 proteins but not their gene names, whereas the other tools and the reference annotation updated the gene names for 10 of the 12 proteins, without necessarily updating their functional descriptions. Two of these cases (ygjP and yhhY) are shown in Table 2. These discrepancies highlight that under- or over-annotation does not necessarily represent an annotation error. Still, it reflects inconsistencies, and the process of manual curation, while considered the gold standard, lacks the speed to extract information from the literature, resulting in higher rates of non-informative annotations than tools do, as seen in Figures 2 and 6.

These problems are not exclusive to prokaryotes; the protein Dmel_CG1239 from *D. melanogaster*, for example, has been shown to exhibit RNA-methyltransferase activity [33]. Despite this information being updated across all tools, the reference remains uninformative, as shown in Table 3. Further, EggNOG misattributed it to a protein methyltransferase, highlighting that although all tools annotated more than the reference, the annotation was not actually improved. There are other unique cases, such as Dmel_CG17739, a recently characterized *D. melanogaster* protein named Drosponin, which is a ligand that interacts with Lipophorin receptors [50]. RefSeq states that Dmel_CG17739 is an uncharacterized protein but also cites the paper in which drosponin was isolated and identified, highlighting RefSeq’s conservative stance.

Furthermore, we observed that some EggNOG descriptions for *S. cerevisiae* proteins were not functionally informative; instead, they referenced gene names for that organism, such as YPR170W-B and YDL144C, as shown in Table 3. These inconsistencies, while technically not wrong, may be due to annotation artifacts generated by the rules used to create the Orthologous Groups (OG) in EggNOG descriptions. The authors describe that the annotations for the OGs are collected from many sources, including free-text descriptions in source genome databases [51]. The most frequently shared information for each OG is then selected using a Support Vector Machine (SVM) classifier [52]. This method may also contribute to the lack of standardization observed in the functional descriptions retrieved from EggNOG throughout this work, which varied considerably in length and format, ranging from extensive paragraphs to very short or self-referential descriptions.

The outputs of eukaryotic annotators also varied significantly amongst themselves. KofamScan may report multiple outputs, but it has built-in adaptive score thresholds that allow any given output to be considered significant [12]. In *D. melanogaster*, this resulted in a 49.1% reduction in retained hits (Figure 4), a very conservative filter compared to other tools. However, due to this filter, KofamScan achieved the highest informative agreement with the reference and the lowest rate of under-annotation. In contrast, InterProScan integrates heterogeneous member databases to identify protein families, domains, and functional sites, generating diverse complementary annotations for a single sequence [10]. In this case, because of its focus on structural annotation, it also had the highest rates of under-annotation in both organisms.

As seen, descriptions of proteins are important, and their measurement can give us a sense of how much a tool annotates. Still, if they are inconsistent, it does not indicate whether different tools produce results that are necessarily incorrect for the same protein; it can only indicate that the tools have different sources of annotation format.

Since protein annotation fundamentally relies on sequence alignment [53, 54], the UniProt ID Mapping Tool was used to standardize the multiple codes generated by each prokaryotic annotator. In this way, we could check concordance with the reference, since we considered only the same code or homologous proteins (UniRef100). However, these agreement metrics are influenced by tool and database designs, which might affect the results more than the quality of each software annotation. For example, Bakta uses UniProtKB and UniRef as its core reference databases, so it has a methodological advantage, as reflected in its high rates of agreement. On the other hand, PGAP relies on translating RefSeq codes to UniProt IDs, and a lag in synchronization could explain its slightly lower rates, as well as the benefit of UniRef100 for this specific tool. Prokka showed the lowest concordance, as it has been discontinued despite its widespread use for ease of installation and deployment. Finally, EggNOG was designed for functional profiling, using a significantly different approach than the other tools. In *B. subtilis*, where the orthology database is heavily centered on strain 168, EggNOG achieved high concordance. In contrast, the match rate for *E. coli* dropped. Upon further investigation, in many instances, EggNOG assigned a homologous biological function (as seen in the functional description analysis). Still, its seed orthologs came from dozens of distinct *E. coli* strains, each with different accession tags.

The design and algorithmic logic of each tool must be accounted for when selecting a pipeline, as these can directly influence the interpretation of results. For example, a pipeline might select a structural domain over a specific physiological function. Pannzer2 annotation, for example, favored secondary domain hit descriptions over actual functional categories for the proteins *timeless,* a well-studied protein, and CG17683, a relatively uncharacterized one (Table 3). In yeast, YPR170W-B was confirmed as a subunit f of the vacuolar (H+)-ATPase complex [28]. However, it was misidentified as ribonuclease kappa by both KofamScan and InterProScan because the two proteins share a similar protein family signature (PF23489). A similar error was also found in Actin (YFL039C), which KofamScan misidentified as centractin (Arp1), a related protein involved in cell structure and movement. In another example, InterProScan correctly predicted the protein family of *S. cerevisiae* XPT1 (YJR133W), which is involved in purine metabolism. However, it was unable to assign a specific protein name and therefore, the protein was misclassified as having an unknown function.

### Practical guidelines for annotation pipeline selection

Together, our findings show that no tool is clearly superior. Even manually curated genomes contain inconsistencies. This leaves researchers with many pipelines to choose from, with no easy way of directly comparing them. Taking this into account, and to assist researchers in selecting the appropriate software for their specific goals, we summarized our benchmark into actionable recommendations in Table 4.

**Table 4.** Practical guidelines for choosing a pipeline to annotate proteins.

| Domain | Goal | Recommendation | Advantages | Trade-offs |
|---|---|---|---|---|
| Prokaryotes | Official NCBI GenBank submission: *Submitting a newly sequenced bacterial genome to public repositories* | PGAP | Direct compliance with NCBI; Highest structural annotation agreement; Near zero under-annotation | Heaviest computational cost (massive database, difficult install); Long runtime |
|  | General-purpose prokaryotic annotation: *Annotating multiple isolates for downstream analyses* | Bakta | Built with UniProt codes; Customizable; Optional light database; Output mirrors Prokka (which is discontinued); Captured newly characterized genes (e.g. *yciO*) | Depends on strict cutoffs and might miss less studied proteins. |
|  | Migrating workflows away from Prokka: *Replacing already existing pipelines built with Prokka without breaking downstream steps* | Bakta |  |  |
| Cross-Domain | Maximum information coverage and Orthology analysis: *annotating potentially novel organisms or needing to extract the maximum information (identifiers and descriptions) possible* | EggNOG | Works for eukaryotes and prokaryotes; Assigns the most identifiers (OG, KEGG, GO…);<br>High sensitivity; Orthology-based transfer | Descriptions are not standardized; Tendency to over-annotate; Large database |
| Eukaryotes | *Extracting precise EC numbers and enzymatic steps for KEGG pathway maps* | KofamScan | Adaptive score thresholds; Integration with KEGG; Useful for metabolic pathway mapping | No gene names (only KOs); Lower identification rates due to strict thresholds |
|  | Lightweight annotation: *annotating eukaryotic proteomes in low-end computers* | Pannzer2 | Web-based access; GO and free-text functional prediction | Dependency on the web server (queue, input size limit); Outputs require cleanup |
|  | Identification of conserved functional sites; Domain architecture: *Exact catalytic domains, active/binding sites and multi-domain organization* | InterProScan | Integrates multiple protein signature databases; Low over-annotation rates; | Large database; Long runtime; Results depend on available signatures; High under-annotation rates due to strict cutoffs |

### Limitations of this study

The variability and inconsistencies (whether intentional design choices or errors) and the fact that all y-omes are constantly being updated make it very difficult to establish a sound benchmark. Therefore, some limitations of our methods must be addressed. A necessary limitation of automated functional benchmarks is reliance on keyword heuristics to categorize information. Informative and non-informative are not necessarily correct and wrong, respectively. For example, the protein Dmel_CG9904 (Table 3) was annotated by EggNOG as a “Putative adipose-regulatory protein (Seipin)” and treated as an under-annotation, even though the output provides a clear and mostly correct description. Additionally, there is currently no reliable and feasible method for systematically determining ground truth for thousands of proteins, which is why our results focus on practical analyses rather than on determining the best software for annotation. Structural prediction also suffers from these limitations, both because prokaryotic genes are set to strict coordinates, which might favor one tool over others, and because eukaryotic genes, for which we deliberately disregarded isoforms and alternative splicing.

## 4. Conclusions

Our benchmark demonstrates that automated genome annotation is far from being a solved problem. Pipelines tended to maximize the amount of information reported, which produced incorrect annotations in some cases but also captured updates not yet present in manually curated references. Across both domains, higher informative agreement came with higher over-annotation. Metrics that reward only the number of informative descriptions can therefore overstate quality, since a “hypothetical” label is itself a meaningful result when no curated evidence exists, and might be more valuable than an annotation that focuses on describing the protein domain. Although most pipelines performed relatively well (with the exception of Prokka), the best choice depends on the organism, the research goal, and the design of each tool’s underlying databases. Finally, we provide all source code and data needed to reproduce our results and to run the same annotation tools on other genomes.

## 5. Methods

### 5.1. Benchmark design

Prokaryotic and eukaryotic functional annotation tools differ fundamentally in their inputs and requirements; accordingly, we designed workflows separately while maintaining the same evaluation principles in both. To benchmark the annotation methods, we selected extensively characterized model organisms. For prokaryotic organisms, we opted for *E. coli* K12 (assembly ASM584v2) and *B. subtilis* 168 (assembly ASM904v1). These genomes represent standard models for Gram-negative and Gram-positive bacteria, respectively. For eukaryotes, we selected *S. cerevisiae* S288C (GCF_000146045.2) and *D. melanogaster* (GCF_000001215.4). For each species, we used the reference genome sequence (FASTA) and the corresponding structural annotation (GFF) for eukaryotes as inputs to the functional annotation pipeline. As ground truth for downstream comparisons, we used the curated RefSeq protein functional annotation retrieved from NCBI for the same assemblies. This reference annotation served as the baseline for comparing tool outputs in terms of coverage and annotation content. The workflow can be visualized in Figure 7.

**Figure 7.**
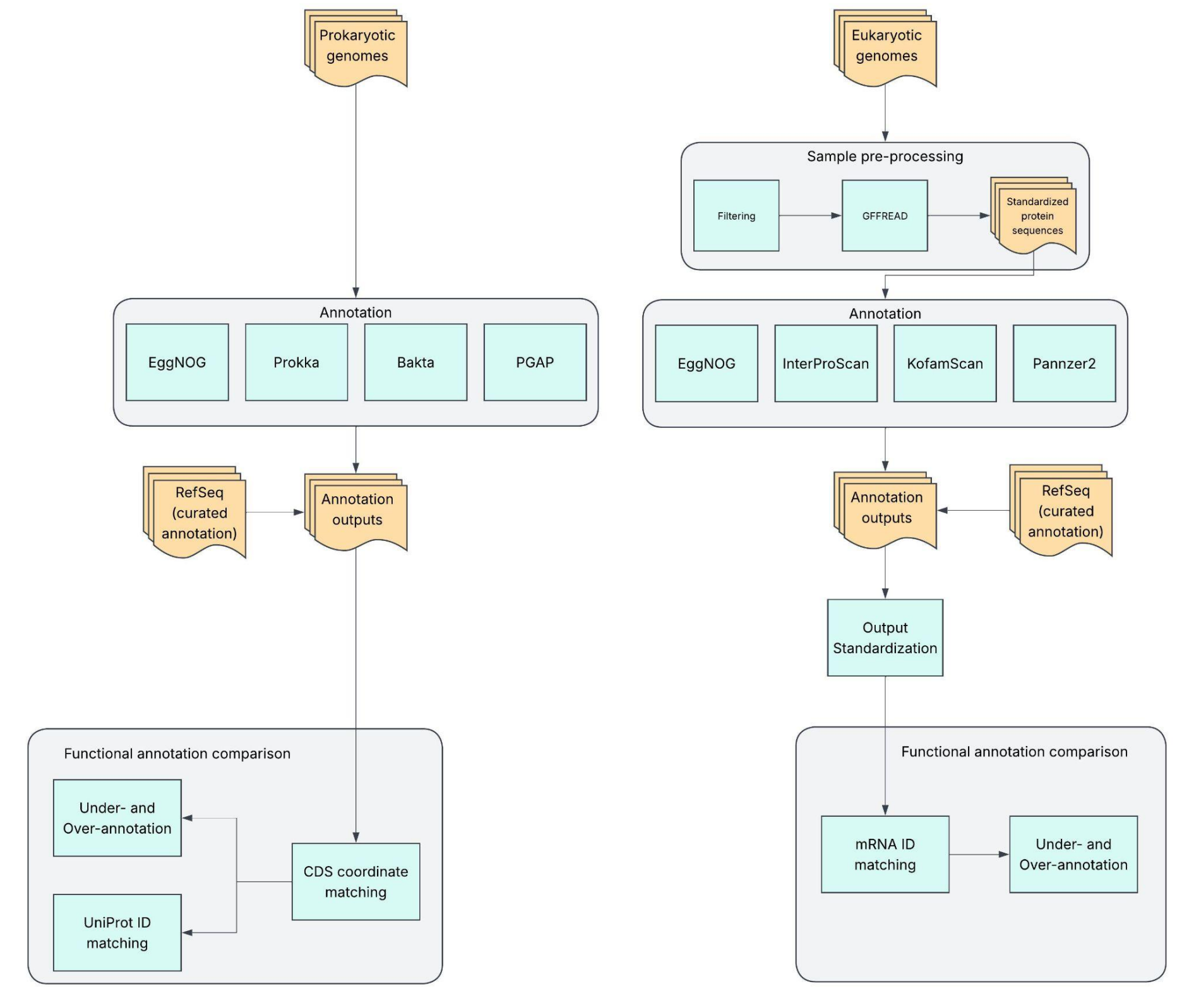
Benchmark design flowchart showing the genomes, tools, and analytical steps for prokaryotic and eukaryotic genome annotation.

### 5.2. Annotation pipeline

#### 5.2.1. Prokaryotic genomes

For the prokaryotic benchmark, we selected four whole-genome functional annotation tools based on their widespread use in the literature: Prokka 1.14.6 [7], Bakta 1.11.3 [42], EggNOG-Mapper2 2.1.13 [9], and NCBI’s PGAP 2026-06-18.build8602 [8]. To ensure reproducibility, we developed a Nextflow pipeline that automates the complete annotation workflow for a given input genome. Each tool was executed with parameter settings that followed its official documentation and recommended usage guidelines. The full pipeline (including eukaryotes), including all configuration files, software versions, and parameter specifications, is openly available in the project repository (https://github.com/computational-chemical-biology/BenchAnnot).

#### 5.2.2. Eukaryotic genomes

Four eukaryotic tools were chosen: KofamScan 1.3.0 [12], EggNOG-mapper 2.1.13 [9], and InterProScan 5.75 [10]. Exceptionally, Pannzer2 [11] was run on its own web platform. For the eukaryotic benchmark, *ab initio* gene prediction was not performed because the selected tools require a pre-existing structural annotation or protein sequences derived from it as input for functional annotation. To ensure comparable inputs across genomes, we extracted protein FASTA files from the GFF annotation associated with each reference genome using GffRead 0.12.8 [55]. Before extraction, we filtered the GFF by removing features with an undefined strand and transcripts annotated as trans-splicing exceptions. All information removed in this step is available in Supplementary Tables 8 and 9. For the analysis process, the final protein results from the tools were aggregated and assessed under the standardized name “RNA_ID”. In the *D. melanogaster* genome, several RNA_IDs corresponded to isoforms of the same protein. For dereduplication purposes, we used locus_tag, which represents a genic locus of origin.

### 5.3. Structural annotation comparison

Prokaryotic annotation tools rely on gene prediction strategies, which are typically built into the software, unlike eukaryotic tools. To that end, we quantitatively assessed the structural consistency of gene predictions by comparing the exact genomic coordinates from each prokaryotic annotation against the ground truth. A gene prediction was considered a True Positive (TP) when its genomic coordinates (exact start and stop positions and strand orientation) matched those of a documented CDS in the ground truth. A False Positive (FP) was defined as a CDS predicted by the tested tool that did not perfectly match the ground-truth genomic coordinates. Conversely, a False Negative (FN) was defined as a curated CDS present in the ground truth that the tool failed to predict. Based on these classifications, the predictive performance of each tool was evaluated using standard binary classification metrics, including precision, recall, and F1-score. By restricting downstream functional comparisons solely to the shared subset of True Positives, we ensured a fair evaluation of functional annotation content, regardless of prior structural prediction errors.

A similar analysis was performed for the eukaryotic tools, accounting for the lack of structural gene prediction. Instead, we evaluated the overlap of protein sets reported by each method. For each tool, we used two types of identifiers to represent the reported hits (i.e., proteins present in the output): RNA_ID, corresponding to the transcript identifier encoding the protein sequence, and locus_tag, a systematic alphanumeric identifier assigned to a genomic locus. The corresponding reference sets were defined based on the RNA_IDs and locus_tags present in the curated reference annotation. We then computed the intersections among these sets. Mitochondrial transcripts were excluded based on species-specific genome annotation identifiers, using mitochondrial locus-associated identifiers for *S. cerevisiae* and the mitochondrial genomic sequence for *D. melanogaster*. Removed mitochondrial RNA_IDs are listed in Supplementary Tables 10 and 11.

Due to the specificities of each tool, the outputs required normalization for comparison and benchmarking. The standardization of the results was based on the FASTA file produced by GFFread, as this file defines the set of sequences effectively provided to the annotation tools. RNA identifiers (RNA_IDs) were kept exactly as they appeared in the FASTA headers and served as the matching unit across the input dataset, tool outputs, and the reference annotation. Because the structure and logic of the output files differ among tools, specific criteria were applied to define the RNA_IDs considered functionally annotated. For Kofam, a single RNA_ID may have multiple hits corresponding to different HMM profiles. To avoid counting the same RNA_ID multiple times, only the first annotation per sequence was retained. Kofam outputs include an indicator (*) for hits whose score exceeds the profile-specific threshold defined for the corresponding KO; therefore, only hits that meet this threshold were considered valid annotations, with only one RNA_ID retained.

For Pannzer2, all submitted RNA_IDs are present in the output file, including sequences for which this tool has no information. Thus, the presence of an RNA_ID does not indicate that Pannzer2 successfully annotated it. For the purpose of comparing annotated RNA_ID sets across tools, an RNA_ID was considered retained only when the PANNZER2 output contained some functional annotation information for that sequence. InterProScan integrates results from multiple databases and methods for identifying protein families, domains, and signatures. For this analysis, only results from databases used for protein family or functional assignment were considered: PANTHER, NCBIfam, SFLD, HAMAP, and PIRSF. Because the same RNA_ID may have multiple entries, the results were subsequently reduced to avoid double-counting of the same sequence, retaining the entry with the lowest error value among the annotations considered. Finally, EggNOG-mapper provides a single consolidated entry per annotated RNA_ID in the output used in this analysis. Therefore, no additional deduplication step was required for this tool.

These tool-specific criteria were applied before comparisons among tools, allowing the Retained RNA_ID metric to represent, for each method, the set of sequences for which the respective tool provided an annotation that met the criteria defined according to its output structure. Additionally, for *D. melanogaster*, only the first-appearing isoform was considered in the analysis.

Both prokaryotic and eukaryotic results were visualized with UpSet plots (Figures 1 and 5). Using these IDs, we also manually selected representative cases of divergent annotations for further analysis. This also allowed us to compare cases of literature-validated annotation and, to some extent, track how up-to-date each tool and the reference are.

### 5.4. Functional annotation comparison

The functional annotation quality was evaluated by 2 different ways: ID matching and product description analysis. Both were done exclusively on the subset of structurally concordant CDSs (prokaryotes) or RNA_IDs (eukaryotes). ID matching was performed solely on the prokaryotic genomes due to the lack of any directly comparable identifiers for eukaryotes. We tested whether the tools identified the correct protein, that is, whether they assigned the same database ID (or equivalent) as the ground truth. Since the tools rely on different databases, we converted all identifiers to UniProtKB accession codes using UniProt’s ID mapping service [56]. To account for small differences in accession numbers that still refer to the same protein, we also retrieved the corresponding UniRef100 clusters. A match was considered correct when a tool assigned an identifier belonging to the same UniProtKB entry or UniRef100 cluster as the reference. Performance was measured as the recall rate (i.e., the percentage of clustered IDs that matched the reference).

Second, we evaluated the functional descriptions for both prokaryotes and eukaryotes. Exact text matching is unreliable because different databases use different naming conventions. Instead, we focused on the biological information content of each description. We classified annotations as either “informative” or “non-informative”. Descriptions containing terms such as “hypothetical”, “putative”, “unknown”, “uncharacterized”, or “DUF” (domain of unknown function) were considered non-informative. By comparing the tools’ classifications against the reference, we assessed changes in annotation quality. This allowed us to measure clear cases of information loss or possible under-annotation, where a known protein was downgraded to “hypothetical”, as well as information gain or possible over-annotation, where a tool assigned a specific function to a CDS that the reference had labeled as “hypothetical”.

## 6. Declarations

### 6.1. Ethics approval and consent to participate

Not applicable.

### 6.2. Consent for publication

Not applicable.

### 6.3. Availability of data and materials

All source code used to generate the results is publicly available on GitHub (https://github.com/computational-chemical-biology/BenchAnnot). The exact input genome files, reference annotations, and outputs generated by each annotation tool, including those produced by the BenchAnnot pipeline and the PANNZER2 web server, are available in Zenodo (https://doi.org/10.5281/zenodo.24354104). Supplementary tables are provided alongside the online version of this article.

### 6.6. Author´s contributions

Conceptualization of this project was made by RRS, MML, BHDO, PRR, and TCB; Data curation: NM, MML, BHDO, and PRR; Formal analysis: MML, BHDO, PRR, and TCB; Funding acquisition: NM and RRS; Investigation: NM, MML, BHDO, PRR, JVCU, GMF, and TCB; Methodology: MML, BHDO, PRR, and TCB; Project administration: RRS; Resources: MML, BHDO, and PRR; Software: MML, BHDO, PRR, and TCB; Supervision: NM and RRS; Validation: MML, BHDO, PRR, and IVSA; Visualization: MML, BHDO, PRR, and IVSA; Writing – original draft: MML, BHDO, and PRR; Writing – review and editing: NM, RRS, MML, BHDO, PRR, IVSA, JVCU, GMF, and TCB.

## 8. Addional files

**Supplementary Table 01 -** *B. subtillis* CDSs, along with genomic coordinates and each tool’s assigned gene name and product description (CSV).

**Supplementary Table 02 -** *E. coli* CDSs, along with genomic coordinates and each tool’s assigned gene name and product description (CSV).

**Supplementary Table 03 -** *S. cerevisiae* RNA IDs, along with locus tags and each tool’s assigned annotation (XLSX)

**Supplementary Table 04 -** *D. melanogaster* RNA IDs, along with locus tags and each tool’s assigned annotation (XLSX).

**Supplementary Table 05 -** All *D. melanogaster* RNA IDs, including isoforms, along with locus tags and each tool’s assigned annotation (XLSX).

**Supplementary Table 06 -** *S. cerevisiae locus tags* exclusive to the reference (XLSX).

**Supplementary Table 07 -** *D. melanogaster locus tags* exclusive to the reference (XLSX).

**Supplementary Table 08 -** *S. cerevisiae* RNA IDs **NOT** included in the analysis (missing strand information, trans-splice, removed by GFF-READ’s filtering, and found by GFF-READ but not in the RefSeq genome) (XLSX).

**Supplementary Table 09 -** *D. melanogaster* RNA IDs **NOT** included in the analysis (missing strand information, trans-splice, removed by GFF-READ’s filtering, and found by GFF-READ but not in the RefSeq genome) (XLSX).

**Supplementary Table 10 -** *S. cerevisiae* removed mitochondrial RNA IDs (TSV).

**Supplementary Table 11 -** *D. melanogaster* removed mitochondrial RNA IDs (XLSX).

